# Differential associations between DNA methylation and longitudinal cortical structure in children and adolescents with and without ADHD

**DOI:** 10.64898/2026.12.15.773731

**Authors:** Jo Wrigglesworth, Valentine Chirokoff, Peter D. Fransquet, Peter Ryabinin, Michael A. Mooney, Jeffrey M. Craig, Tim J. Silk

## Abstract

**Background:** Neuroimaging studies demonstrate cortical differences in children with ADHD, but the molecular mechanisms remain unclear. Extending prior work identifying 12 CpGs with varying longitudinal DNA methylation (DNAm) across ADHD outcomes, we examined whether associations between DNAm and regional cortical change differ by ADHD status.

**Methods:** Seventy-nine youth (9.5-11.9 years, 43% ADHD) provided 3T T1-weighted MRI and saliva samples across two (n=58) or three waves (n=21). Cortical thickness (CT; 8 regions) and surface area (SA; 46) were extracted. Linear mixed models tested whether ADHD status moderated associations between baseline DNAm and cortical change over time; robust linear regression examined the same moderation association between DNAm change and cortical change. Moderators were ADHD history (ADHD vs. Controls), ADHD outcome (Remitted or Persistent ADHD) vs. Controls, and Remitted vs. Persistent ADHD. ADHD history findings were tested for replication in an independent cohort (n=116, mean age 11.1 ± 2.4 years, 48% ADHD).

**Results:** ADHD history moderated associations between baseline DNAm (cg02968116, cg12881363, cg17657037) and SA change over time. In youth with ADHD relative to controls, higher baseline DNAm was associated with more positive SA slopes (increase or attenuated decrease) in frontal, temporal and cingulate regions. Moderation effects appeared in both cohorts, though CpG-region combinations differed. Associations between baseline DNAm (cg17601216) and change in left temporal lobe and left fusiform gyrus CT over time differed between Remitted and Persistent ADHD.

**Conclusion:** Epigenetic associations with regional SA differ between ADHD and controls, whereas associations with regional CT vary by ADHD outcome, highlighting the need to examine neuroimaging-epigenetic relationships across diagnostic groups.

## INTRODUCTION

Attention-deficit/hyperactivity disorder (ADHD) is a common neurodevelopmental condition, impacting ∼5% of children and adolescents worldwide [1]. Clinical symptoms vary within and between individuals, and can persist into adulthood [2, 3]. Why there are such discrepancies remains unclear, though genetic and environmental influences play a role [4]. There has been a surge of interest into the role of epigenetic mechanisms in ADHD, which regulate when and where a gene is expressed in response to genetic and environmental influences [5]. The most widely studied epigenetic mechanism is DNA methylation (DNAm; addition of a methyl molecule to a cytosine of a cytosine-phosphate-guanine ‘CpG’ dinucleotide), which has been linked to brain development [6] and neurodevelopmental disorders [7, 8]. Concordantly, neuroimaging studies demonstrate regional brain differences in ADHD. The largest mega-analysis to date, from the ENIGMA consortium ADHD Working Group, showed marked differences in the cortical structures of children with ADHD, including a lower regional surface area and cortical thickness [9], but the molecular underpinning of these differences remains unclear.

Several epigenome-wide studies (EWAS) have identified individual CpG sites where DNAm in peripheral tissue differed between ADHD cases and controls [10–15]. From a cohort of children and adolescents with and without ADHD, our own EWAS identified 12 CpGs where longitudinal patterns varied by the clinical course of ADHD – comparing Remitted ADHD/Persistent ADHD to typically developing controls, or between Remitted and Persistent ADHD groups [16]. A number of these sites annotate to genes found to be expressed in the brain, and/or were associated with several disease classes, including mental health or nervous system disorders. While postmortem studies have reported evidence of ADHD-related DNAm in the brain [17, 18], they cannot capture the dynamic nature of epigenetic and brain development in living individuals [19, 20]. Therefore, there remains a need for neuroimaging-epigenetic research to establish the extent to which epigenetic markers from accessible tissues, like saliva, can inform on the cortical structural differences in ADHD.

There have been a few investigations into the direct relationship between peripherally sourced DNAm and structural neuroimaging in ADHD [21, 22], but these studies are limited to a case-control or cross-sectional study design. Moreover, they do not inform on whether the strength and direction of the relationship between DNAm and brain structures varies by ADHD status. We set to address this gap by expanding our current EWAS work to determine whether DNAm at these 12 CpGs are differentially associated with longitudinal measures of cortical structures across groups with or without ADHD, or by ADHD outcomes (Remitted and Persistent ADHD). Lastly, we will test whether findings replicate in an independent cohort.

## METHODS

### Study participants

Data for this study comes from the Neuroimaging of the Children’s Attention Project (NICAP) [23], a sub-study of the Children’s Attention Project (CAP) [24]. Recruitment into CAP has been described in detail elsewhere [24]. Briefly, community sample (aged 6-8 years) was recruited from one of 43 socio-economically diverse Melbourne primary schools, and screened for ADHD symptoms using independent parent and teacher reports on the Conners 3 ADHD index [25]. A diagnosis of ADHD was confirmed using the NIMH Diagnostic Interview Schedule for Children-IV (DISC-IV) [26].

Coinciding with the 36-month follow-up, when children were 10 years of age, participants were invited to participate in the NICAP sub-study [23]. Two additional visits were conducted at 18-month intervals, when participants were 11.5 and 13 years of age. At each assessment, participants provided a biological sample for epigenetic analysis and completed an MRI scan. Diagnostic assessments for ADHD were repeated at the participants first and last assessment. Each visit was conducted at the same site, located at the Murdoch Children’s Research Institute (MCRI), Melbourne, Australia.

Participants were classified with a history of ADHD if they met current diagnostic criteria at the first wave of epigenetic sampling, or 3 years earlier at the initial recruitment. ADHD participants received a further grouping of remittance or persistence based on diagnostic data at the final wave: participants continuing to meet criteria were classified with Persistent ADHD; those no longer meeting criteria at the final wave were defined as Remitted ADHD. Controls did not meet criteria for ADHD at any wave. One eligible participant was excluded as they did not meet the criteria for ADHD but was reported to take ADHD medications.

The current study included participants who provided epigenetic and neuroimaging data at two (n=58) or three (n=21) visits. This study was approved by the Royal Children’s Hospital Human Research Ethics Committee, Melbourne, Australia (#34071). Written informed consent was obtained from the parents/guardians.

### DNA methylation pre-processing and quality control

Genomic DNA from saliva samples were bisulphite treated and hybridised to the Infinium MethylationEPIC BeadChip array, version 1.0 (Illumina, San Diego, CA, USA) at NTX-Dx (Diagenode, Ghent, Belgium).

DNAm data pre-processing and quality control (QC) methods followed the Maksimovic and colleagues (2016) Bioconductor workflow [27], as detailed elsewhere [16]. Briefly, poor-quality samples (detection *p*>0.01) were removed before subset quantile normalisation was applied across all visits [28, 29]. Probes were then removed if they had a poor-quality signal (113,011 with detection *p*>0.01); located on a sex chromosome (n=16,376); overlapped a single nucleotide polymorphism (SNP) at the CpG interrogation and/or extension site (n=26,455), or were cross-hybridising (n=34,471 mapped to multiple locations) [30]. M-values (log2 ratio of methylated to unmethylated signal intensities) were calculated for the total of 675,546 quality-controlled CpGs.

From a longitudinal EWAS involving a larger group of NICAP participants [16], of which some are included in the current study, our team identified 12 CpGs where longitudinal DNAm differed between Remitted or Persistent ADHD groups and Controls (8 CpGs), or by ADHD outcome (Remitted ADHD vs. Persistent ADHD; 4 CpGs). We extend these findings by determining whether DNAm differences at these 12 CpGs are reflected in associations with cortical structures that vary by ADHD status.

The impact of cell-type heterogeneity on DNAm was controlled in statistical models using estimates of epithelial-cell proportions from the EpiDISH ‘*centEpiFibIC.m*’ reference panel [31]. Models were also adjusted for batch to remove technical bias from varying runs of plates.

### MRI acquisition and preprocessing

Neuroimaging data was collected on a research-dedicated 3-Tesla Siemens scanner, using a 32-channel head coil (Siemens, Erlangen, German) located at the MCRI, The Royal Children’s Hospital, Melbourne, Australia. Structural T1-weighted images were acquired using a modified multi-echo magnetization-prepared rapid gradient-echo (MEMPRAGE) sequence with in-scanner motion correction (TR=2530 ms; TE=1.77, 3.51; 5.32, 7.2 ms; flip angle=7°; field of view=230 mm^2^; slices=176; voxel size=0.9 mm^3^). Scans were acquired at the first two visits using a TIM Trio scanner, then on a MAGNETOM Prisma scanner at the final assessment, following an upgrade. Sensitivity analyses are performed, consisting of statistical models with an added scanner covariate, to ensure scanner-related biases did not confound statistically significant results.

Images were pre-processed using the FreeSurfer (v6.0) longitudinal pipeline [32], which incorporates non-parametric non-uniform intensity normalisation (N3), intensity normalisation, and skull stripping (http://surfer.nmr.mgh.harvard.edu/). Inverse consistent registration with submillimetre reconstruction [33] and a longitudinal processing stream was used to generate a robust, unbiased within-subject template space using all available participant scans. The template was used to initialise segmentation of each time point, providing anatomical information to enhance reliability and statistical power [32, 34]. All raw structural images and cortical reconstructions underwent visual and automatic QC through MRIQ (v0.14.2) [35], followed by a region-by-region QC, conducted according to the ENIGMA pipeline (https://github.com/ENIGMA-git/ENIGMA-FreeSurfer-protocol). QC excluded 18 participants with an excessive artefact or head movement. Imputation was performed for missing regions using the *missForest* package in R [36].

Mean cortical thickness (CT) and surface area (SA) were extracted for 54 regions of the Desikan-Killany-Tourville (DKT) atlas [37]. To reduce risk of a false positive findings, this study analysed the left- and right-hemisphere of regions identified by the ENIGMA Consortium ADHD Working Group as differing between child ADHD cases and controls (8 and 46 in total for CT and SA, **Table 1**) [9]. When several significant regions are identified, we summarise the results using the regions approximate lobe location (i.e., frontal, parietal, temporal, occipital and cingulate in **Table 1**) [38].

**Table 1.**
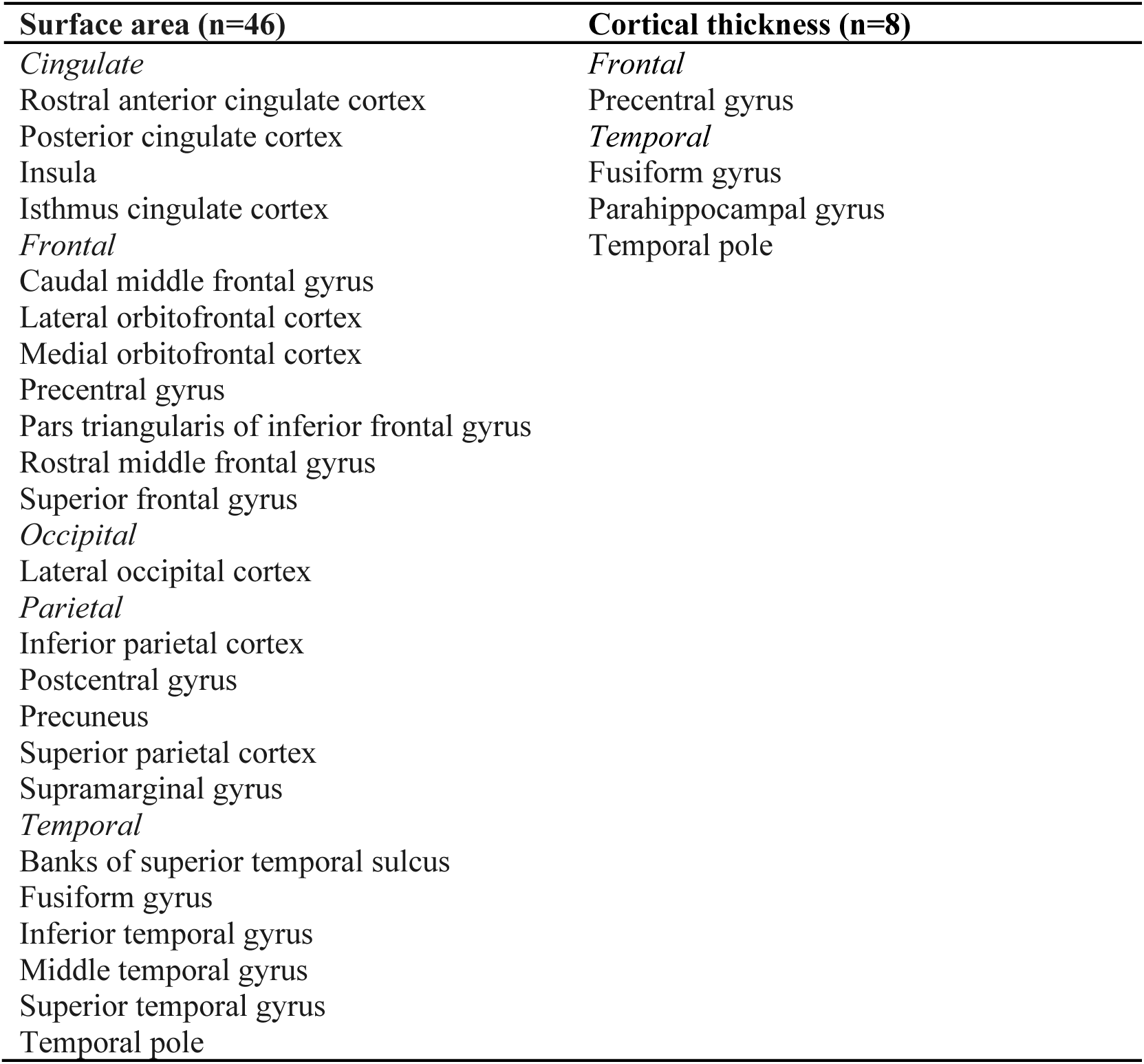
List of selected brain regions used in the analyses of surface area and cortical thickness.

| **Surface area (n=46)** | **Cortical thickness (n=8)** |
|---|---|
| *Cingulate* | *Frontal* |
| Rostral anterior cingulate cortex | Precentral gyrus |
| Posterior cingulate cortex | *Temporal* |
| Insula | Fusiform gyrus |
| Isthmus cingulate cortex | Parahippocampal gyrus |
| *Frontal* | Temporal pole |
| Caudal middle frontal gyrus |  |
| Lateral orbitofrontal cortex |  |
| Medial orbitofrontal cortex |  |
| Precentral gyrus |  |
| Pars triangularis of inferior frontal gyrus |  |
| Rostral middle frontal gyrus |  |
| Superior frontal gyrus |  |
| *Occipital* |  |
| Lateral occipital cortex |  |
| *Parietal* |  |
| Inferior parietal cortex |  |
| Postcentral gyrus |  |
| Precuneus |  |
| Superior parietal cortex |  |
| Supramarginal gyrus |  |
| *Temporal* |  |
| Banks of superior temporal sulcus |  |
| Fusiform gyrus |  |
| Inferior temporal gyrus |  |
| Middle temporal gyrus |  |
| Superior temporal gyrus |  |
| Temporal pole |  |

Given evidence that intracranial volume (ICV) continually changes across adolescence [39], and that adjustment for ICV during this developmental period may bias results [40], we did not include ICV as a covariate in the surface area models.

### Replication cohort

Oregon ADHD-1000 is a longitudinal cohort study with a case-control design [41]. Recruitment, diagnostic criteria for ADHD and biological methodologies align with those used by NICAP, detailed in the **Supplementary Methods**. For this study, participants with two or three timepoints of epigenetic and neuroimaging data were included, collected across 9 waves. Given that the epigenetic data from the Oregon ADHD-1000 cohort was processed in two separate batches, models included a covariate to adjust for batch. As in the Primary cohort, neuroimaging data was collected across two scanner upgrades at each wave. Therefore, statistically significant findings that survived multiple comparison correction were further tested for robustness to scanner effects, using sensitivity analyses that account for scanner differences.

### Statistical analysis

We conducted several analyses in R (version 4.4., R Core Team, 2023). These methods are described in full in the **Supplementary Methods**. Briefly, we examined whether ADHD status moderated the association between baseline DNAm and change in cortical structures over time using linear mixed models (LMM). Models were separately run for each CpG and cortical region, and included a fixed three-way interaction between ADHD status, DNAm and time, and were adjusted for sex, medication use, and baseline epithelial cell-proportions and batch. Each participant was included as a random intercept. Findings surviving multiple correction were further analysed within each diagnostic group using stratified LMM’s including a fixed two-way interaction between baseline DNAm and time, and adjusted for covariates used in the main study models (medication use only for ADHD groups).

To examine whether ADHD status moderated the association between change in DNAm and change in cortical structure, we calculated residual change scores. For each CpG and cortical region, we regressed last-visit values onto first-visit values, and saved the residuals. Each residual represents change that is not explained by the baseline value, with positive values indicating a larger increase (or smaller decrease) than expected. The moderation effect of ADHD status on the relationship between epigenetic and brain residual change scores was analysed through robust linear regression models, using the *rlm* function from the *MASS* R package. Models regressed cortical residual change onto a two-way interaction between ADHD status and DNAm residual change scores, and adjusted for sex and medication use. Separate models were run for each CpG and brain region.

Moderation was assessed using group comparisons: 1) history of ADHD vs. Controls, 2) ADHD outcome groups (Remitted or Persistent ADHD) vs. Controls, and 3) between Remitted ADHD and Persistent ADHD. For each of the three sets of moderators, we corrected for multiple testing across all CpG sites and brain region combinations using a Benjamini-Hochberg false discovery rate (FDR) corrected p-value less than 5% [42].

Analyses comparing cases with a history of ADHD and controls were replicated using data from the Oregon ADHD-1000 cohort (as described above). Moderation by ADHD outcome could not be replicated because 86% of the ADHD participants included in the longitudinal analyses still met diagnostic criteria at the last available timepoint with imaging data, leaving too few participants with remitted ADHD to test moderation.

## RESULTS

### Study participants

The Primary cohort (NICAP) consisted of 79 participants who provided epigenetic and neuroimaging data at baseline (aged between 9.5 and 11.9 years), and across two (n=58, mean duration 2.51 ± 0.79 years from first to last visit) and/or three timepoints (n=21, mean of 2.78 ± 0.23 years). Thirty-four had a history of ADHD at wave one, of which, 53% maintained a persistent diagnosis at follow-up (Persistent ADHD), and 47% no longer met criteria for ADHD at their follow-up assessment (Remitted ADHD). We further summarise our primary cohort by the participants ADHD status at follow-up in **Supplementary Table 1**. All diagnostic groups were comparable by sex (fishers exact *p*>0.05). Within the ADHD group, 10 participants were reported to use prescribed medications for behavioural treatment at one or more visit. Among these, more than half (Remitted ADHD=2; Persistent ADHD=4) reported medication use at each assessment.

For the Replication cohort (Oregon ADHD-1000), a total of 116 participants provided epigenetic and neuroimaging data at baseline (aged between 7.3 and 17.0 years, collected across visits 1-8), and had completed a second (n=116) and/or third timepoint of data collection (n=34). Fifty-six had a diagnosis of ADHD at their baseline assessment, of which 55% had reported using medication at any time. Like the Primary cohort, diagnostic groups were non-significantly different by sex (*x*^2^=2.1, *p*=0.144).

Included participants from the Primary and Replication cohorts are summarised in **Table 2**.

**Table 2.** Characteristics of Primary (NICAP) and Replication (Oregon ADHD-1000) study cohorts.

|  | **Primary (NICAP) cohort** |  | **Replication (Oregon) cohort** |  |
| **Participant characteristics:** | **Controls** | **ADHD** | **Controls** | **ADHD** |
|---|---|---|---|---|
| **n (% male)** |  |  |  |  |
| *T1* | 45(73%) | 34(74%) | 60(57%) | 56(71%) |
| *T2* | 45(73%) | 34(74%) | 60(57%) | 56(71%) |
| *T3* | 15(100%) | 6(83%) | 22(50%) | 12(75%) |
| **Chronological age, mean (range)** |  |  |  |  |
| *T1* | 10.4(9.5-11.9) | 10.5(9.8-11.5) | 10.7(7.3-15.9) | 11.5(7.3-17.0) |
| *T2* | 12.3(10.9-14.2) | 13.0(11.0-14.5) | 13.1(9.3-18.0) | 13.9(9.9-19.5) |
| *T3* | 13.1(12.2-14.3) | 13.3(12.5-14.0) | 15.8(12.1-18.9) | 16.2(12.3-18.2) |
| **Medication use anytime, Yes (%)** |  |  |  |  |
| *T1* | 0(0%) | 10(30%) | 0(0%) | 31(55%) |
| *T2* | 0(0%) | 7(23%) | 0(0%) | 38(68%) |
| *T3* | 0(0%) | 1(20%) | 0(0%) | 7(58%) |

*Missing chronological data for Primary cohort at T1 (Controls=1), and medication use at T1(Controls=2; ADHD=1), T2 (Controls=3; ADHD=3) and T3 (Controls=1; ADHD=1).*

### ADHD status as a moderator of associations between baseline DNA methylation and longitudinal cortical structures

In the Primary cohort we first examined whether associations between baseline DNAm and cortical development differ by ADHD status. Findings for each of the three sets of moderators - (1) history of ADHD vs. Controls, (2) ADHD outcome groups (Remitted ADHD or Persistent ADHD) vs. Controls, and (3) Remitted ADHD vs. Persistent ADHD – are summarised in the subsections below. Replication was tested for comparison 1.

#### 1) ADHD history compared to Controls

Using data from the Primary cohort, analyses identified 10 CpGs (cg00060320, cg02968116, cg11124426, cg12577151, cg12881363, cg17601216, cg17657037, cg19892195, cg21443143, cg26901352) with a significant three-way interaction effect on regional SA, and 4 CpGs (cg02968116, cg17657037, cg26901352, cg15550572) with a significant three-way interaction effect on regional CT (**Figure 1**). Findings for regional CT did not survive correction for multiple comparisons, while 3 CpGs that had a positive interaction effect on regional SA remained significant after FDR-correction: in the ADHD group relative to Controls, higher baseline DNAm was associated with a more positive change in SA over time of the left banks of the superior temporal sulcus (cg12881363), right medial orbitofrontal gyrus (cg17657037), and right rostral anterior cingulate cortex (cg02968116) (**Supplementary Table 2**). These findings were robust to scanner effects (cg12881363: 0.32[0.19, 0.46], *FDRp*=0.004; cg17657037: 0.22[0.13, 0.31], *FDRp*=0.004; cg02968116: 0.11[0.06, 0.17], *FDRp*=0.033). Not all the stratified LMMs reached uncorrected significance (*p*<0.05), but confirmed a positive relationship between baseline DNAm and change in regional SA over time for ADHD cases (cg02968116: 0.11[0.06, 0.17], *uncorrected-p*<0.001; cg12881363: 0.06[-0.001, 0.11], *uncorrected-p*=0.064; cg17657037: 0.05[-0.002, 0.09], *uncorrected-p*=0.068), illustrated as an increase or attenuated decrease in SA over time at higher DNAm levels (**Supplementary Figure 1**). Whereas models for Controls confirmed a weak to moderate negative relationship between baseline DNAm and change in regional SA over time (cg02968116: −0.01[-0.04, 0.02], *uncorrected-p*=0.680; cg12881363: −0.22[-0.33, −0.10], *uncorrected-p*=0.001; cg17657037: −0.11[-0.20, −0.03], *uncorrected-p*=0.011), presented as a stable or decrease in SA over time at higher DNAm levels (**Supplementary Figure 1**).

**Figure 1.**
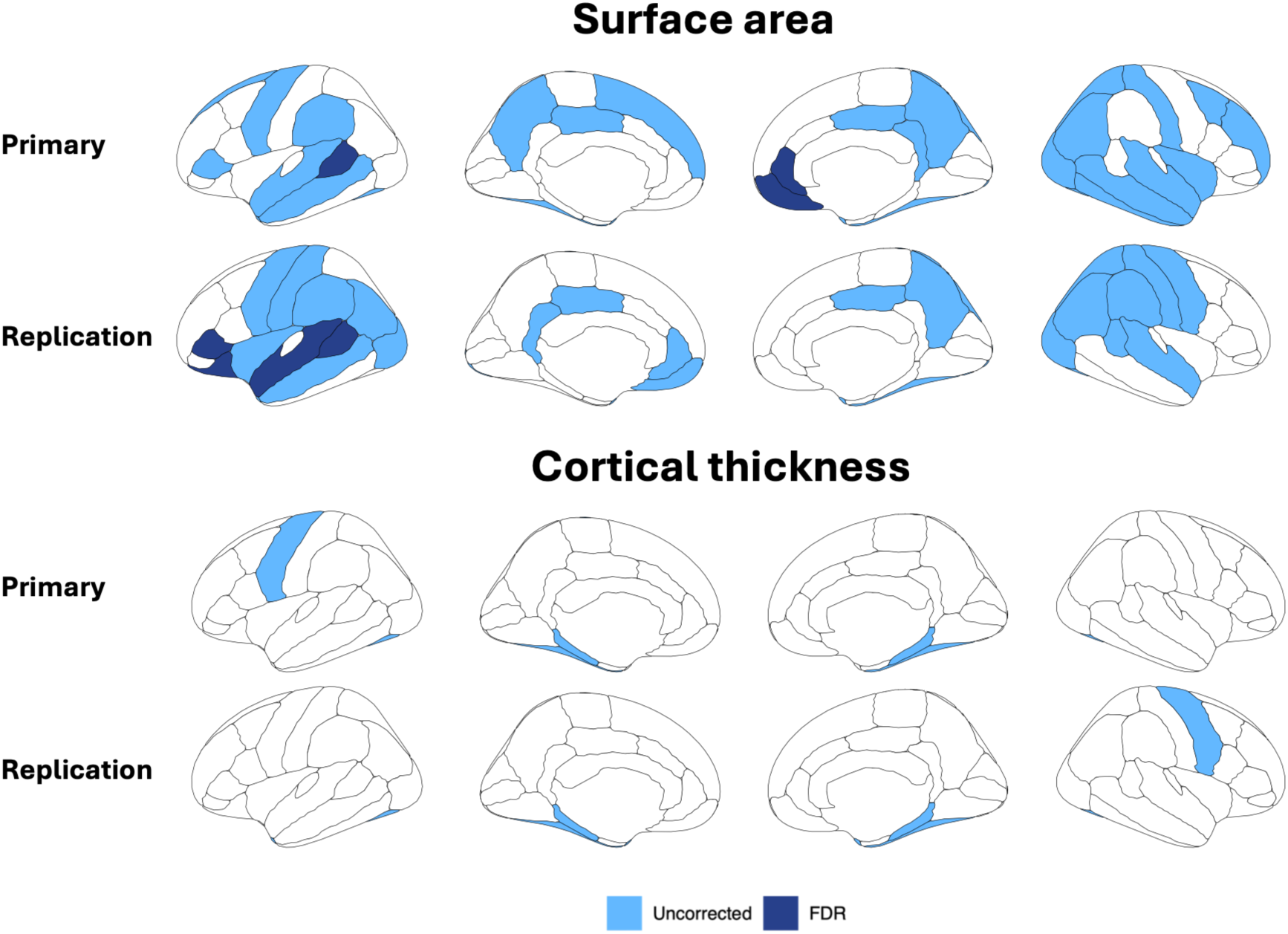
ADHD status as a moderator of the association between baseline DNA methylation and the change in surface area and cortical thickness over time, presenting findings which reached statistical significance at an uncorrected p-value (‘Uncorrected’) and remained significant after correction for multiple comparisons (‘FDR’) in the Primary (NICAP) and Replication (Oregon ADHD-1000) cohorts.

In the Replication cohort, analyses continued to show a significant interaction effect on regional SA that survived FDR-correction, whereas there were no interaction effects on regional CT remaining after correction (**Figure 1**). However, SA findings did not replicate those of the Primary cohort at the level of individual CpGs. Notably, ADHD status significantly moderated the association between baseline DNAm and change in SA over time of left banks of the superior temporal sulcus, but this was a negative interaction that was linked to cg19892195 (**Supplementary Table 3**), and is inconsistent with the positive interaction for cg12881363 in the Primary cohort. Although the negative interaction at cg19892195 was also observed in the Primary cohort, it was only nominally significant (*uncorrected p<0.05*). Replication analyses identified four additional FDR-significant interactions, which did not reach nominal significance in the Primary cohort (*uncorrected p*>0.05). All related to regional SA on the left hemisphere: higher baseline DNAm was associated with a more positive change in SA over time of the lateral orbitofrontal gyrus (cg17657037) and pars triangularis (cg19892195), as well as a more negative change over time in the pars triangularis and superior temporal pole (cg12577151) of the ADHD group relative to Controls. In the Replication cohort, all FDR-significant findings for the banks of the superior temporal sulcus (−0.08 [-0.12, −0.05], FDRp=0.004), lateral orbitofrontal gyrus (0.15 [0.09, 0.22], *FDRp*=0.004), pars triangularis (cg19892195: 0.10[0.05, 0.14], *FDRp*=0.023; cg12577151: −0.11[-0.16, −0.06], *FDRp*=0.007), and superior temporal pole (−0.07[-0.10, −0.03], *FDRp*=0.024) were robust to scanner effects.

#### 2) ADHD outcome groups (Remitted and Persistent ADHD) and Controls

Analyses comparing ADHD outcome groups (Remitted/Persistent ADHD) to Controls identified 8 CpGs with a significant interaction effect on regional SA (cg02208776, cg11124426, cg12577151, cg12881363, cg15550572, cg17657037, cg19892195 and cg26901352), and 5 CpGs with a significant interaction effect on regional CT (cg12577151, cg15550572, cg17657037, cg19892195 and cg26901352) (**Supplementary Table 4**). Findings for CT did not survive correction for multiple comparisons, whereas two CpGs associated with regional SA remained. In both the Remitted ADHD and Persistent ADHD groups, higher baseline DNAm at cg12881363 was associated with a more positive change in SA over time of the left banks of the superior temporal sulcus, compared to Controls; in the Persistent ADHD group, higher baseline DNAm at cg17657037 was also associated with a more positive change in SA of the right medial orbitofrontal gyrus over time, relative to Controls. These findings were robust to scanner upgrades (cg12881363: Remitted ADHD=0.32[0.16, 0.47], *FDRp*=0.035; Persistent ADHD=0.32[0.16, 0.47], *FDRp*=0.035; cg17657037: Persistent ADHD=0.23[0.13, 0.33], *FDRp*=0.024). Stratified LMMs confirmed the positive relationship between baseline DNAm and SA of the left banks of the superior temporal sulcus (cg12881363) and right medial orbitofrontal cortex (cg17657037) in both Remitted ADHD (cg12881363: 0.05[-0.04, 0.14], *uncorrected-p*=0.278; cg17657037=0.003[-0.08, 0.09], *uncorrected-p*=0.953) and Persistent ADHD groups (cg12881363: 0.04(−0.02, 0.11), *uncorrected-p=*0.194; cg17657037: 0.05[-0.02, 0.13], *uncorrected-p*=0.192), illustrated as an increase or attenuated decline in SA over time at higher DNAm levels (**Figure 2**). While the negative relationship between baseline DNAm and regional SA in the controls (cg12881363: −0.22(−0.33, −0.10), *uncorrected-p*=0.001; cg17657037: −0.11[-0.20, −0.03], *uncorrected-p*=0.011) is shown for both regions as a decrease in SA over time at higher DNAm levels (**Figure 2**). Across all stratified analyses, results were only significant for the Control group.

**Figure 2.**
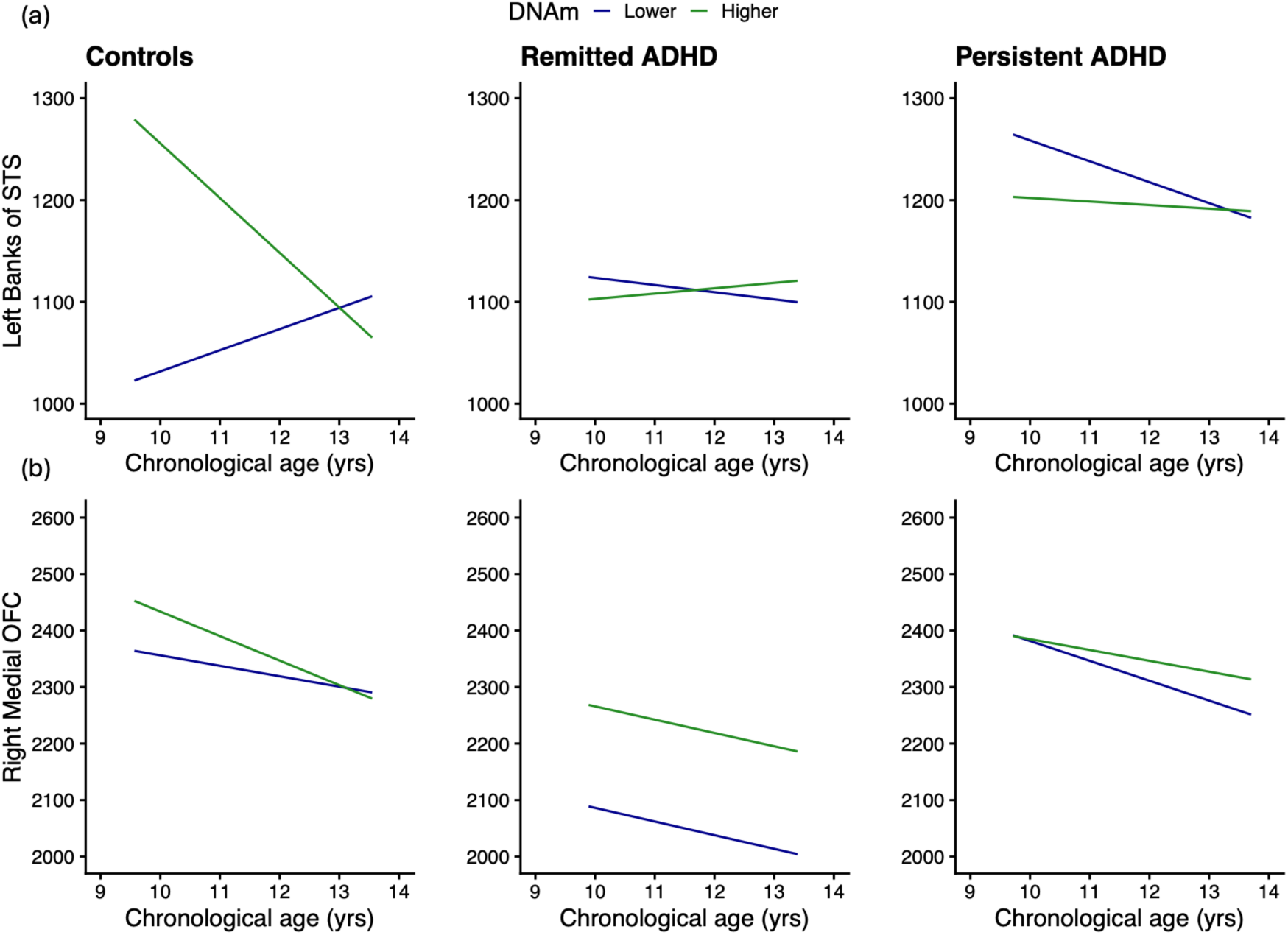
Surface area development as a function of lower (blue) or higher (green) baseline DNAm, illustrating the varying influence of DNAm at CpG cg12881363 on the left banks of the superior temporal sulcus (a) and DNAm at CpG cg17657037 on the right medial orbitofrontal cortex (b) across Controls, Remitted ADHD and Persistent ADHD. *Legend: blue lines are DNAm values one standard deviation below the mean; green lines are DNAm values one standard deviation above the mean*.

#### 3) ADHD outcome of remitted and persistent ADHD

In separate models contrasting Remitted to Persistent ADHD groups, analyses identified 3 CpGs with a significant interaction with regional SA (cg00060320, cg17601216, cg21443143) and 2 CpGs with a significant interaction with CT (cg02968116 and cg17601216), of which only two findings relating to CT survived FDR-correction: higher baseline DNAm at cg17601216 was associated with a more positive change in CT over time of the left fusiform gyrus and left temporal pole in the Remitted ADHD group, relative to Persistent ADHD (**Supplementary Table 5**). In contrast, higher baseline DNAm at cg02968116 was associated with a more negative change in CT over time of the right temporal pole in the Remitted ADHD group relative to Persistent ADHD. Only findings related to DNAm at cg17601216 were robust to scanner upgrades (left fusiform: 0.51[0.27, 0.75], *FDRp*=0.024; left temporal pole: 0.77[0.49, 1.04], *FDRp*<0.001), while results for cg02968116 had not survived FDR-correction (right temporal pole: −0.51[-0.79, −0.23], *FDRp*=0.077). We corroborate the direction of association relating to cg17601216 through stratified LMMs, shown in **Figure 3**: in Remitted ADHD groups, higher baseline DNAm was associated with a stable (left temporal pole: 0.38[0.20, 0.57], *uncorrected-p*=0.001), or attenuated decline (left fusiform: 0.14[0.02, 0.26], *uncorrected-p*=0.032) in CT over time; Persistent ADHD groups, higher baseline DNAm was associated with a decrease in CT over time (left fusiform: −0.40[-0.63, −0.17], *uncorrected-p*=0.004; left temporal pole: −0.39[-0.55, −0.22], *uncorrected-p*<0.001).

**Figure 3.**
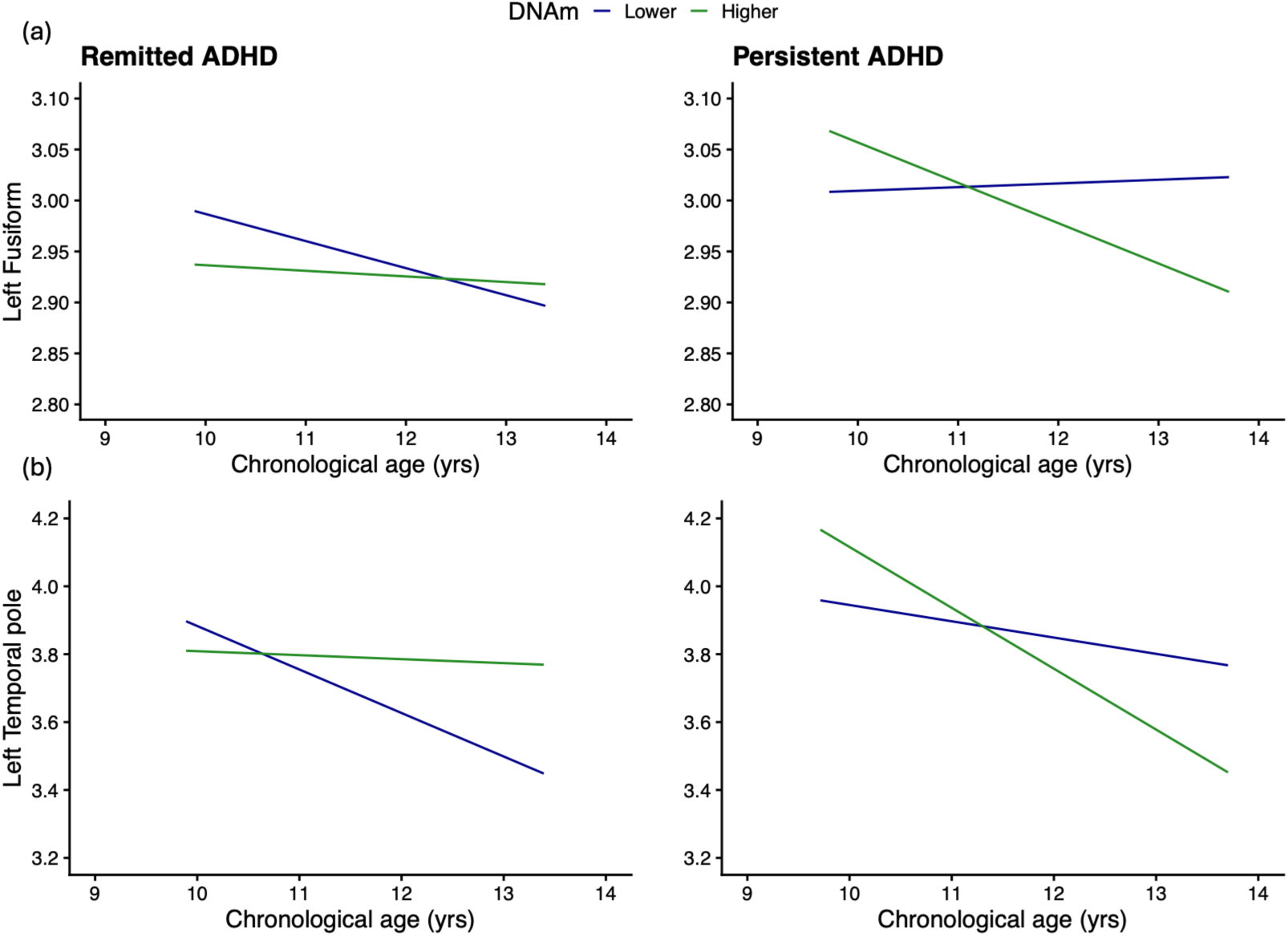
Cortical thickness development as a function of lower (blue) or higher (green) baseline levels of DNAm, illustrating the varying influence of DNAm at CpG cg17601216 on the left fusiform gyrus (a) and left temporal pole (b) in Remitted ADHD and Persistent ADHD. *Legend: blue lines are DNAm values one standard deviation below the mean; green lines are DNAm values one standard deviation above the mean*.

### ADHD status differences on change in DNA methylation and change in cortical structures

Residual change scores were used to determine whether associations between DNAm change and change in cortical structures were moderated by ADHD status. Moderation was tested using the same group comparisons as the baseline DNAm analyses. Full results are reported in the **Supplementary Results**. Briefly, in the Primary cohort, no interaction effects survived FDR-correction in any group comparison. In the Replication cohort, where only the moderator of ADHD vs. controls was tested, no interaction effects survived FDR-correction, consistent with the Primary cohort.

## DISCUSSION

Our prior work identified 12 CpGs showing differential longitudinal DNAm patterns across ADHD status [16]. We extended that work by conducting the first known study to examine whether these epigenetic patterns are reflected in varying associations between DNAm (baseline or change) and cortical development across diagnostic groups. Focusing on cortical regions previously implicated in childhood ADHD [9], we found evidence that ADHD status moderated the association between baseline DNAm and cortical development, but little evidence that there were group differences in the relationship between DNAm change and cortical change. Surface area (SA) and cortical thickness (CT) showed distinct patterns: the association between baseline DNAm and SA differed between ADHD groups (ADHD history, Remitted or Persistent ADHD) and controls, whereas the association between baseline DNAm and CT was moderated by ADHD outcome (Remitted vs. Persistent ADHD). The CpGs linked to CT showed little overlap with those linked to SA, suggesting there may be distinct epigenetic correlates for different cortical structures, consistent with previous genetic evidence [43, 44]. Group differences between ADHD and Controls was tested in a second independent cohort, and continued to highlight a significant moderation effect on associations between baseline DNAm and regional SA, though the combination of CpG-to-cortical region did not replicate those found in the Primary cohort.

This study compared epigenetic associations with SA between children and adolescents with and without ADHD, focusing on regions that Hoogman et al (2019) linked to diagnostic differences and had reported a smaller surface area in ADHD [9]. We highlighted 3 CpGs (cg12881363, cg17657037, cg02968116) at which ADHD status was a moderator of the association between baseline DNAm and change in SA over time of the frontal, temporal and cingulate areas. At the first of the three sites (cg12881363), higher baseline DNAm in the ADHD group was associated with a greater increase in SA over time of the left banks of the superior temporal sulcus, whereas controls showed a steeper decline. The CpG annotates to *MOV10L1*, a gene long considered exclusive to the germ line, but recently found to be expressed in adult brain tissues [45]. It also plays a key role in piwi-interacting RNAs (piRNA) production [46–48], and evidence links this biological pathway to neuronal development [49, 50], brain plasticity and behaviour [51–53]. At the second CpG (cg17657037), ADHD status also had a positive moderating effect, but higher baseline DNAm in the ADHD group was associated with an attenuated decline in SA over time of the right medial orbitofrontal cortex, relative to the greater decline in controls. This pattern of cortical development is consistent with longitudinal neuroimaging evidence that showed lobar SA in typically developing youths to increase in childhood and then decline in adolescence, and that individuals with ADHD follow a similar trajectory but with a delay [54]. The candidate site annotates to *ITGB1BP3* (also known as *NMRK2*) which encodes an enzyme essential for converting nicotinamide riboside (NR) into nicotinamide mononucleotide (NMN), a precursor of nicotinamide adenine dinucleotide (NAD+) [55]. Animal study evidence shows expression of this enzyme to rise markedly after neural injury, highlighting a function that may be important for the neuronal response to stress [56]. NR supplementation has also been shown to support brain development, including synaptic pruning in pups and neurogenesis in adults [57]. We followed up the initial findings for these two CpGs by comparing ADHD outcome groups (Remitted and Persistent ADHD) to controls, and found similar moderation effects in these same cortical regions, suggesting either a general effect of ADHD (cg12881363) or an effect driven by persistent symptoms (cg17657037). Notably, separate analyses within each diagnostic group highlighted a stronger epigenetic and SA relationship in controls, and therefore, this pattern may be consistent with a protective role of DNAm at these CpG sites. At the third CpG (cg02968116), a positive moderating effect of ADHD status also suggested higher baseline DNAm in ADHD was associated with greater increases in SA over time of the right rostral anterior cingulate cortex, which contrasted a stable change in the controls. Interestingly, and unlike the two previous CpGs, further analyses showed no significant differences between the Remitted or Persistent ADHD groups to Controls, and the effect was strongest in ADHD rather than controls. A distinguishing feature of this CpG site is its location in an enhancer region, which are genomic regions known to regulate gene expression through long-distance interactions with gene promoter regions [58], and contrasts the two previous sites, located in protein-coding regions. This could suggest that different epigenetic processes are involved [59], though would require confirmation in larger samples.

For CT, we identified a significant positive interaction between baseline DNAm at cg17601216 and ADHD outcome (Remitted ADHD vs. Persistent ADHD). Higher baseline DNAm was associated with attenuated cortical thinning in the left temporal pole and fusiform gyrus in Remitted ADHD, whereas the Persistent ADHD group showed a steeper decline over time. This pattern of cortical thinning is consistent in direction with a recent longitudinal neuroimaging study of adolescents from the ABCD cohort, which identified accelerated cortical thinning of three regions also located in the frontal lobe (i.e., right caudal middle frontal gyrus and bilateral superior frontal gyri) in persistent ADHD, compared with the remitted ADHD group [60]. Though related to a cortical region not studied here, Shaw et al (2006) also reported a significance difference in regional CT trajectories between groups with a better or worse ADHD symptom outcome, with evidence supporting a normalisation of CT in remitted ADHD [61].

While we are not aware of any other work to investigate whether epigenetic associations with CT vary according to ADHD status, there has been a prior examination into the direct relationship between ADHD-related DNAm and CT [21]. In youths with ADHD (aged 6-15 years), Park et al (2015) reported a negative association between SLC6A4 promoter DNAm and occipito-temporal thickness [21]. While this cross-sectional study had not found an association with any of the cortical regions identified here, this is likely related to methodological differences – notably, distinct candidate CpGs, regional versus vertex-wise analytic approaches, and variation by ADHD status. While differences by ADHD outcome could not be tested in our Replication cohort, the absence of a significant differences between the ADHD and Control groups underscores the need for future studies to examine this relationship at the level of ADHD outcomes (Remitted ADHD vs. Persistent ADHD). Notably, our prior work [62] linked genetic variants to DNAm at this CpG (*trans-meQTL*), and therefore, whether these diagnostic differences in neuroimaging-epigenetic associations are driven by downstream genetic variation also warrants further investigation.

The CpG identified through analyses of CT annotates to the gene *PHF20L1*, which is predominantly known for its epigenetic role in promoting cancer [63]. While little is known about this gene in relation to neurodevelopment, our prior work had identified patterns of gene expression in developing brain tissue, including the neocortex of the temporal region [16]. Its role in maintaining stability of the *Sox2* gene has also been considered a point of interest for neurodevelopmental disorders [63], given *Sox2* has a well-established role in nervous system development [64–66], and is considered a candidate risk gene for other psychiatric disorders, such as schizophrenia [67–69]. Whether the increased DNAm of *PHF20L1* is a marker of altered *Sox2* expression and subsequent change in developing brain structures is yet to be examined, but could be an area worthy of further investigation.

This study has several strengths. First and foremost, the current study is one of the first to investigate whether DNAm is associated with SA and CT across childhood and adolescence, and whether these relationships vary according to ADHD status. We leverage this study by including replication analyses that used data from a second, larger independent cohort of children and adolescents with and without ADHD (Oregon ADHD-1000), with of a similar mean age at baseline (10.4 ± 0.5 years versus 11.1 ± 2.4 years).

Notwithstanding these strengths, this study has several limitations. While this cohort had data across three visits, most individuals attended two assessments, and across a limited age range. Moreover, ADHD status was assessed at the first and final wave, but was not reassessed concurrently with the second wave. Consequently, while participants with persistent ADHD or without ADHD continued to meet their respective diagnostic criteria at the final wave, it was not possible to determine whether remission occurred during the 18-month intervals between waves 1 and 2 or between waves 2 and 3 for a small subset of participants classified as having remitted ADHD.

These findings are limited to epigenetic markers measured from saliva, and therefore cannot inform directly on DNAm in brain tissue. Moreover, our findings cannot inform on other peripheral sources like whole blood or buccal which may have stronger associations with brain structures [70]. Thus, while some studies report relative stability of DNAm across tissue types [71], patterns are highly tissue- and cell-specific, and these findings should be interpreted with caution. While we performed replication using an independent cohort, data was not available for all 12 CpGs, and there was insufficient data to compare epigenetic-brain associations by ADHD outcome (Remitted or Persistent ADHD). Moreover, to maintain statistical power and achieve model convergence, we made the decision to remove plate as a batch covariate, and alternatively used ‘Cohort’ as a covariate for batch. This represents epigenetic differences arising when merging data from two independent EWAS experiments – one performed in 2016 and a second in 2023. Lastly, while our choice to select brain regions using prior knowledge would have reduced our risk of a false positive, we had not replicated the reported differences between our diagnostic groups, and may have been observed in other structures not included here.

In conclusion, this is one of the first studies to investigate whether the direction and strength of the association between epigenetics and cortical structure varies by ADHD status. Our findings showed an association between DNA methylation in late childhood and longitudinal measures of regional surface area that differed between ADHD and typically developing controls. This was distinct from epigenetic associations with longitudinal measures of cortical thickness, which varied by ADHD outcome (remitted versus persistent symptoms). These results highlight the value of examining these relationships separately within each diagnostic group, which may help inform more personalised approaches. Given the emerging nature of this field, further investigation using large longitudinal cohort data is warranted.

## Supporting information

Supplementary Methods and Results

## DATA AVAILABILITY STATEMENT

Data from the Children’s Attention Project cohort are available via Lifecourse: https://lifecourse.melbournechildrens.com/cohorts/cap-and-nicap/. The data that support the findings of this study are available on request from the corresponding author, upon reasonable request.

## ACKNOWLEDGEMENTS

A special thanks to all the children and families for their participation in this study. This work was supported by the MASSIVE HPC facility (www.massive.org.au). We would also like to acknowledge Joel Nigg and his staff for the development of the Oregon ADHD-1000 cohort and samples, and the Oregon Health & Science University (OHSU) Center for Mental Health Innovation, who provided the support to prepare the lab and statistical data for the overall study cohort.

## FINANCIAL SUPPORT

The work was funded by the National Health and Medical Research Council of Australia (NHMRC; grant #2029361) and a grant from the Waterloo Foundation. The broader Children’s Attention Project (CAP) and the Neuroimaging of the Children’s Attention Project (NICAP) cohort was funded by NHMRC (grants #1065895 and #1008522). The Oregon ADHD-1000 was supported by the National Institute of Mental Health of the National Institutes of Health under award numbers R37MH059105 and R01MH131685.

## CONFLICTS OF INTERESTS

The author(s) declare none.

## AUTHOR CONTRIBUTION

J.W.: data curation, conceptualization, methodology, formal analysis, writing – original draft, and visualization. V.C.: data curation, writing – review & editing. P.D.F.: data curation, writing – review and editing. P.R.: data curation, methodology, formal analysis, writing – review & editing. M.M.: project administration, resources, methodology, writing – review & editing. J.M.C.: project administration, resources. T.J.S.: supervision, project administration, resources, conceptualization, methodology, writing – review & editing.

## Notes

### Competing Interest Statement

The authors have declared no competing interest.

## REFERENCES

1. Cortese S, Song M, Farhat LC, Yon DK, Lee SW, Kim MS, et al. Incidence, prevalence, and global burden of ADHD from 1990 to 2019 across 204 countries: data, with critical re-analysis, from the Global Burden of Disease study. Mol Psychiatry. 2023;28(11):4823–30.

2. Fayyad J, Sampson NA, Hwang I, Adamowski T, Aguilar-Gaxiola S, Al-Hamzawi A, et al. The descriptive epidemiology of DSM-IV Adult ADHD in the World Health Organization World Mental Health Surveys. Atten Defic Hyperact Disord. 2017;9(1):47–65.

3. Shaw P, Sudre G. Adolescent attention-deficit/hyperactivity disorder: understanding teenage symptom trajectories. Biological psychiatry. 2021;89(2):152–61.

4. Faraone SV, Banaschewski T, Coghill D, Zheng Y, Biederman J, Bellgrove MA, et al. The World Federation of ADHD International Consensus Statement: 208 Evidence-based conclusions about the disorder. Neurosci Biobehav Rev. 2021;128:789–818.

5. Cecil CAM, Nigg JT. Epigenetics and ADHD: Reflections on Current Knowledge, Research Priorities and Translational Potential. Mol Diagn Ther. 2022;26(6):581–606.

6. Gapp K, Woldemichael BT, Bohacek J, Mansuy IM. Epigenetic regulation in neurodevelopment and neurodegenerative diseases. Neuroscience. 2014;264:99–111.

7. Dall’Aglio L, Muka T, Cecil CAM, Bramer WM, Verbiest M, Nano J, et al. The role of epigenetic modifications in neurodevelopmental disorders: A systematic review. Neurosci Biobehav Rev. 2018;94:17–30.

8. Wheater ENW, Stoye DQ, Cox SR, Wardlaw JM, Drake AJ, Bastin ME, et al. DNA methylation and brain structure and function across the life course: A systematic review. Neurosci Biobehav Rev. 2020;113:133–56.

9. Hoogman M, Muetzel R, Guimaraes JP, Shumskaya E, Mennes M, Zwiers MP, et al. Brain Imaging of the Cortex in ADHD: A Coordinated Analysis of Large-Scale Clinical and Population-Based Samples. Am J Psychiatry. 2019;176(7):531–42.

10. Walton E, Pingault JB, Cecil CA, Gaunt TR, Relton CL, Mill J, et al. Epigenetic profiling of ADHD symptoms trajectories: a prospective, methylome-wide study. Mol Psychiatry. 2017;22(2):250– 6.

11. Wilmot B, Fry R, Smeester L, Musser ED, Mill J, Nigg JT. Methylomic analysis of salivary DNA in childhood ADHD identifies altered DNA methylation in VIPR2. J Child Psychol Psychiatry. 2016;57(2):152–60.

12. Goodman SJ, Burton CL, Butcher DT, Siu MT, Lemire M, Chater-Diehl E, et al. Obsessive-compulsive disorder and attention-deficit/hyperactivity disorder: distinct associations with DNA methylation and genetic variation. Journal of neurodevelopmental disorders. 2020;12(1):23.

13. Mooney MA, Ryabinin P, Wilmot B, Bhatt P, Mill J, Nigg JT. Large epigenome-wide association study of childhood ADHD identifies peripheral DNA methylation associated with disease and polygenic risk burden. Transl Psychiatry. 2020;10(1):8.

14. Carvalho G, Costa T, Nascimento AM, Wolff BM, Damasceno JG, Vieira LL, et al. DNA methylation epi-signature and biological age in attention deficit hyperactivity disorder patients. Clin Neurol Neurosurg. 2023;228:107714.

15. Li SC, Kuo HC, Huang LH, Chou WJ, Lee SY, Chan WC, et al. DNA Methylation in LIME1 and SPTBN2 Genes Is Associated with Attention Deficit in Children. Children (Basel). 2021;8(2).

16. Wrigglesworth J, Chirokoff V, Fransquet PD, Craig JM, Silk TJ. Longitudinal DNA methylation dynamics distinguish persistent and remitted attention-deficit/hyperactivity disorder in childhood and adolescence. Eur Psychiatry. 2026;69(1):e98.

17. Meijer M, Sudre G, Ahn K, Fu MPY, Shaw P. Brain region and cell type-specific DNA methylation profiles in association with ADHD. Sci Rep. 2025;15(1):35078.

18. Shastri GG, Sudre G, Ahn K, Jung B, Kolachana B, Auluck PK, et al. Cortico-striatal differences in the epigenome in attention-deficit/ hyperactivity disorder. Transl Psychiatry. 2024;14(1):189.

19. Mulder RH, Neumann A, Cecil CAM, Walton E, Houtepen LC, Simpkin AJ, et al. Epigenome-wide change and variation in DNA methylation in childhood: trajectories from birth to late adolescence. Hum Mol Genet. 2021;30(1):119–34.

20. Tamnes CK, Walhovd KB, Dale AM, Ostby Y, Grydeland H, Richardson G, et al. Brain development and aging: overlapping and unique patterns of change. Neuroimage. 2013;68:63–74.

21. Park S, Lee JM, Kim JW, Cho DY, Yun HJ, Han DH, et al. Associations between serotonin transporter gene (SLC6A4) methylation and clinical characteristics and cortical thickness in children with ADHD. Psychol Med. 2015;45(14):3009–17.

22. Fujisawa TX, Nishitani S, Makita K, Yao A, Takiguchi S, Hamamura S, et al. Association of Epigenetic Differences Screened in a Few Cases of Monozygotic Twins Discordant for Attention-Deficit Hyperactivity Disorder With Brain Structures. Front Neurosci. 2021;15:799761.

23. Silk TJ, Genc S, Anderson V, Efron D, Hazell P, Nicholson JM, et al. Developmental brain trajectories in children with ADHD and controls: a longitudinal neuroimaging study. BMC Psychiatry. 2016;16:59.

24. Sciberras E, Efron D, Schilpzand EJ, Anderson V, Jongeling B, Hazell P, et al. The Children’s Attention Project: a community-based longitudinal study of children with ADHD and non-ADHD controls. BMC Psychiatry. 2013;13:18.

25. Conners CK. Conners third edition (Conners 3). Los Angeles, CA: Western Psychological Services. 2008:203–2.

26. Shaffer D, Fisher P, Lucas CP, Dulcan MK, Schwab-Stone ME. NIMH Diagnostic Interview Schedule for Children Version IV (NIMH DISC-IV): description, differences from previous versions, and reliability of some common diagnoses. J Am Acad Child Adolesc Psychiatry. 2000;39(1):28–38.

27. Maksimovic J, Phipson B, Oshlack A. A cross-package Bioconductor workflow for analysing methylation array data. F1000Res. 2016;5:1281.

28. Touleimat N, Tost J. Complete pipeline for Infinium((R)) Human Methylation 450K BeadChip data processing using subset quantile normalization for accurate DNA methylation estimation. Epigenomics. 2012;4(3):325–41.

29. Wu Z, Aryee MJ. Subset quantile normalization using negative control features. J Comput Biol. 2010;17(10):1385–95.

30. Pidsley R, Zotenko E, Peters TJ, Lawrence MG, Risbridger GP, Molloy P, et al. Critical evaluation of the Illumina MethylationEPIC BeadChip microarray for whole-genome DNA methylation profiling. Genome Biol. 2016;17(1):208.

31. Teschendorff A, Zheng S. EpiDISH: Epigenetic Dissection of Intra-Sample-Heterogeneity. 2023.

32. Reuter M, Schmansky NJ, Rosas HD, Fischl B. Within-subject template estimation for unbiased longitudinal image analysis. Neuroimage. 2012;61(4):1402–18.

33. Tian Q, Zaretskaya N, Fan Q, Ngamsombat C, Bilgic B, Polimeni JR, et al. Improved cortical surface reconstruction using sub-millimeter resolution MPRAGE by image denoising. Neuroimage. 2021;233:117946.

34. Reuter M, Fischl B. Avoiding asymmetry-induced bias in longitudinal image processing. Neuroimage. 2011;57(1):19–21.

35. Esteban O, Birman D, Schaer M, Koyejo OO, Poldrack RA, Gorgolewski KJ. MRIQC: Advancing the automatic prediction of image quality in MRI from unseen sites. PLoS One. 2017;12(9):e0184661.

36. Stekhoven DJ, Bühlmann P. MissForest—non-parametric missing value imputation for mixed-type data. Bioinformatics. 2012;28(1):112–8.

37. Desikan RS, Ségonne F, Fischl B, Quinn BT, Dickerson BC, Blacker D, et al. An automated labeling system for subdividing the human cerebral cortex on MRI scans into gyral based regions of interest. Neuroimage. 2006;31(3):968–80.

38. Klein A, Tourville J. 101 labeled brain images and a consistent human cortical labeling protocol. Front Neurosci. 2012;6:171.

39. Mills KL, Goddings AL, Herting MM, Meuwese R, Blakemore SJ, Crone EA, et al. Structural brain development between childhood and adulthood: Convergence across four longitudinal samples. Neuroimage. 2016;141:273–81.

40. Marshall AT, Adise S, Kan EC, Sowell ER. Longitudinal Sex-at-Birth and Age Analyses of Cortical Structure in the ABCD Study. J Neurosci. 2025;45(10).

41. Nigg JT, Karalunas SL, Mooney MA, Wilmot B, Nikolas MA, Martel MM, et al. The Oregon ADHD-1000: A new longitudinal data resource enriched for clinical cases and multiple levels of analysis. Dev Cogn Neurosci. 2023;60:101222.

42. Benjamini Y, Hochberg Y. Controlling the false discovery rate: a practical and powerful approach to multiple testing. Journal of the Royal statistical society: series B (Methodological). 1995;57(1):289–300.

43. Hegarty IJ, Lazzeroni LC, Raman MM, Hallmayer JF, Cleveland SC, Wolke ON, et al. Genetic and environmental influences on corticostriatal circuits in twins with autism. J Psychiatry Neurosci. 2020;45(3):188–97.

44. van Drunen L, Dobbelaar S, Crone EA, Wierenga LM. Genetic and environmental influences on structural brain development from childhood to adolescence: A longitudinal twin study on cortical thickness, surface area, and subcortical volume. Dev Cogn Neurosci. 2024;68:101407.

45. Sjostedt E, Zhong W, Fagerberg L, Karlsson M, Mitsios N, Adori C, et al. An atlas of the protein-coding genes in the human, pig, and mouse brain. Science. 2020;367(6482).

46. Vourekas A, Zheng K, Fu Q, Maragkakis M, Alexiou P, Ma J, et al. The RNA helicase MOV10L1 binds piRNA precursors to initiate piRNA processing. Genes Dev. 2015;29(6):617–29.

47. Zheng K, Wang PJ. Blockade of pachytene piRNA biogenesis reveals a novel requirement for maintaining post-meiotic germline genome integrity. PLoS Genet. 2012;8(11):e1003038.

48. Zheng K, Xiol J, Reuter M, Eckardt S, Leu NA, McLaughlin KJ, et al. Mouse MOV10L1 associates with Piwi proteins and is an essential component of the Piwi-interacting RNA (piRNA) pathway. Proc Natl Acad Sci U S A. 2010;107(26):11841–6.

49. Ghosheh Y, Seridi L, Ryu T, Takahashi H, Orlando V, Carninci P, et al. Characterization of piRNAs across postnatal development in mouse brain. Sci Rep. 2016;6:25039.

50. Zhao PP, Yao MJ, Chang SY, Gou LT, Liu MF, Qiu ZL, et al. Novel function of PIWIL1 in neuronal polarization and migration via regulation of microtubule-associated proteins. Mol Brain. 2015;8:39.

51. Nandi S, Chandramohan D, Fioriti L, Melnick AM, Hebert JM, Mason CE, et al. Roles for small noncoding RNAs in silencing of retrotransposons in the mammalian brain. Proc Natl Acad Sci U S A. 2016;113(45):12697–702.

52. Leighton LJ, Wei W, Marshall PR, Ratnu VS, Li X, Zajaczkowski EL, et al. Disrupting the hippocampal Piwi pathway enhances contextual fear memory in mice. Neurobiol Learn Mem. 2019;161:202–9.

53. Moore RS, Kaletsky R, Murphy CT. Piwi/PRG-1 Argonaute and TGF-beta Mediate Transgenerational Learned Pathogenic Avoidance. Cell. 2019;177(7):1827–41 e12.

54. Shaw P, Malek M, Watson B, Sharp W, Evans A, Greenstein D. Development of cortical surface area and gyrification in attention-deficit/hyperactivity disorder. Biol Psychiatry. 2012;72(3):191–7.

55. Bieganowski P, Brenner C. Discoveries of nicotinamide riboside as a nutrient and conserved NRK genes establish a Preiss-Handler independent route to NAD+ in fungi and humans. Cell. 2004;117(4):495–502.

56. Sasaki Y, Araki T, Milbrandt J. Stimulation of nicotinamide adenine dinucleotide biosynthetic pathways delays axonal degeneration after axotomy. J Neurosci. 2006;26(33):8484–91.

57. Ear PH, Chadda A, Gumusoglu SB, Schmidt MS, Vogeler S, Malicoat J, et al. Maternal Nicotinamide Riboside Enhances Postpartum Weight Loss, Juvenile Offspring Development, and Neurogenesis of Adult Offspring. Cell Rep. 2019;26(4):969–83 e4.

58. Perenthaler E, Yousefi S, Niggl E, Barakat TS. Beyond the Exome: The Non-coding Genome and Enhancers in Neurodevelopmental Disorders and Malformations of Cortical Development. Front Cell Neurosci. 2019;13:352.

59. Jones PA. Functions of DNA methylation: islands, start sites, gene bodies and beyond. Nat Rev Genet. 2012;13(7):484–92.

60. Hou W, Zhu D, Sahakian BJ, Cortese S, Langley C, Luo L, et al. Cortical thinning and hippocampal expansion as brain signatures of attention deficit hyperactivity disorder symptom trajectories. Nature Mental Health. 2026;4(2):263–78.

61. Shaw P, Lerch J, Greenstein D, Sharp W, Clasen L, Evans A, et al. Longitudinal mapping of cortical thickness and clinical outcome in children and adolescents with attention-deficit/hyperactivity disorder. Archives of general psychiatry. 2006;63(5):540–9.

62. Wrigglesworth J, Chirokoff V, Fransquet PD, Anderson V, Bellgrove MA, Silk TJ. Genetic and environmental factors associated with DNA methylation across childhood and adolescence in individuals with and without attention-deficit/hyperactivity disorder. bioRxiv. 2026:2026.10. 20.760579.

63. Wang Y, Hu Q, Zhao H, Zeng L, Zhao Z, Li X, et al. PHF20L1: An Epigenetic Regulator in Cancer and Beyond. Biomolecules. 2025;15(7).

64. Sikorska M, Sandhu JK, Deb-Rinker P, Jezierski A, Leblanc J, Charlebois C, et al. Epigenetic modifications of SOX2 enhancers, SRR1 and SRR2, correlate with in vitro neural differentiation. J Neurosci Res. 2008;86(8):1680–93.

65. Graham V, Khudyakov J, Ellis P, Pevny L. SOX2 functions to maintain neural progenitor identity. Neuron. 2003;39(5):749–65.

66. Hutton SR, Pevny LH. SOX2 expression levels distinguish between neural progenitor populations of the developing dorsal telencephalon. Dev Biol. 2011;352(1):40–7.

67. Lee J, Song S, Lee J, Kang J, Choe EK, Lee TY, et al. Impaired migration of autologous induced neural stem cells from patients with schizophrenia and implications for genetic risk for psychosis. Schizophr Res. 2022;246:225–34.

68. Wang Q, Chen R, Cheng F, Wei Q, Ji Y, Yang H, et al. A Bayesian framework that integrates multi-omics data and gene networks predicts risk genes from schizophrenia GWAS data. Nat Neurosci. 2019;22(5):691–9.

69. Won H, de la Torre-Ubieta L, Stein JL, Parikshak NN, Huang J, Opland CK, et al. Chromosome conformation elucidates regulatory relationships in developing human brain. Nature. 2016;538(7626):523–7.

70. Walton E, Baltramonaityte V, Calhoun V, Heijmans BT, Thompson PM, Cecil CAM. A systematic review of neuroimaging epigenetic research: calling for an increased focus on development. Mol Psychiatry. 2023;28(7):2839–47.

71. Nishitani S, Isozaki M, Yao A, Higashino Y, Yamauchi T, Kidoguchi M, et al. Cross-tissue correlations of genome-wide DNA methylation in Japanese live human brain and blood, saliva, and buccal epithelial tissues. Transl Psychiatry. 2023;13(1):72.

