## Supplementary Methods and Results for "Differential associations between DNA methylation and longitudinal cortical structure in children and adolescents with and without ADHD"

#### Replication cohort

##### *Study participants*

The Oregon ADHD-1000 is a multilevel longitudinal cohort study with a case-control design. Inclusion criteria are described elsewhere [1]. Briefly, volunteers from the community were recruited through widespread public outreach and mass mailings, and then screened to identify potential cases of ADHD and non-ADHD controls [1]. ADHD status was confirmed by two clinicians at the first assessment, and then annually using all information from parent and teacher rating scales, child intellectual testing, and a semi-structured diagnostic parent interview, achievement testing screeners and clinician and psychometrician written observations [1]. A small number of participants were considered ‘Other’ as only one reporter rated notable symptoms, or the case was considered subthreshold/not otherwise specified (e.g., had 4 symptoms with impairment), or the child was reported taking a disqualifying medication, such as an anti-depressant [1]. Medication use was evaluated at 6 months intervals for the first 3 years of study, and then annually using parent- and participant self-reports [1]. A subset of children provided a saliva sample during study visits, starting at their first wave onwards. Structural magnetic resonance images (MRI) images were also collected at each study wave (not always at the same time of saliva sample collection). Epigenetic and neuroimaging preprocessing procedures are described in the subsections below.

For the current study, we included participants with two or three waves of epigenetic and neuroimaging data. Participants were removed if they had not met criteria for ADHD but reported using stimulant or psychoactive medications, or were a new case for ADHD at follow-up (but did not meet criteria at baseline). Epigenetic data for the Oregon ADHD-1000 cohort is comprised of two batches processed separately; therefore, models included a covariate to adjust for batch.

*DNA methylation preprocessing and quality control*

Genomic DNA was isolated from saliva collected at each wave, from Oragene$^{R}$ cups (DNA Genotek Inc., Kanata, ON, Canada), using the manufacturer’s protocol [1]. Bisulfite converted DNA was assessed for methylation using the Illumina MethylationEPIC BeadChip (Illumina, Inc). Data cleaning and processing are detailed elsewhere [2]. Briefly, DNA methylation (DNAm) data was normalised using smooth quantile normalisation, and nuisance probes were removed. This includes probes with a poor-quality signal (detection $p<0.01$ in at least one sample); mapping to multiple genomic locations or measure methylation at polymorphic sites (MAF of $\geq 0.01$); non-autosomal probes, or probes missing from the EPIC manifest [1]. Of the 12 candidate CpGs, two (cg02208776 and cg02968116) were not available for the Replication cohort, and therefore only 10 were analysed - cg00060320, cg11124426, cg12577151, cg12881363, cg15550572, cg17601216, cg17657037, cg19892195, cg21443143, and cg26901352.

*MRI acquisition and preprocessing*

MRI data was collected using a research-dedicated 3-Tesla Siemens Tim Trio Magnetom scanner at the Oregon Health and Science University’s (OHSU) Advanced Imaging Research Center (AIRC), using a 12-channel head coil (Siemens, Erlangen, German) [1]. Data was also collected after upgrades to a 3-Tesla Siemens Prisma scanner, which used a 32-head coil. A single T1-weighted image was acquired at each assessment (Trio: TR=2300 ms, TE=3.58 ms, orientation=sagittal, field of view=256 × 256 matrix and voxel resolution=1mm x 1mm x 1.1 mm; Prisma: TR=2500 ms, TE=2.88 ms, orientation=sagittal, field of view=256 × 256 matrix and voxel resolution=1mm isotropic). Similar to the Primary cohort, images were pre-processed using the default FreeSurfer (v6.0) longitudinal pipeline [3]. Image Quality Control (QC) was carried out using the methods outlined by the ABCD study [4]. This included visual assessments of motion, intensity inhomogeneity, white matter underestimation, pial overestimation, and magnetic susceptibility artifacts. Subjects were rated for inclusion (1) or exclusion (0) on each of the QC categories, and were excluded from the study if they were rated as exclusion on any of the above visual assessments.

#### Statistical analysis

To test whether ADHD status moderated the association between DNAm (baseline or change) and longitudinal measures of cortical structures, we conducted several analyses in R (version 4.4., R Core Team, 2023). Moderation was assessed using three sets of group comparisons: 1) history of ADHD vs. Controls, 2) ADHD outcome groups (Remitted or Persistent ADHD) vs. Controls, and 3) between Remitted ADHD and Persistent ADHD. For each set of moderators, we corrected for multiple testing across all CpG sites and brain region combinations using a Benjamini-Hochberg false discovery rate (FDR) corrected p-value less than 5% [5].

Linear mixed models (LMM) were used to examine whether associations between baseline DNAm and longitudinal cortical structures varied by ADHD status, using the *lmer* function from the *lmerTest* package [6]. Models included a fixed three-way interaction between ADHD status, DNAm and time (ADHD status * DNAm * time), and adjusted for sex, medication use, and baseline epithelial cell-proportions and batch. Each participant was included as a random intercept to account for within-subject correlations across repeated MRI measurements. Time represents the difference between the grand-mean centred age at first sample collection and the participants age at each visit. Surface area, cortical thickness, and time were scaled across all participants and timepoints, while time-invariant continuous measures of baseline DNAm and epithelial cell-proportions were scaled across all participants. Separate models were run for each CpG and cortical region. Findings surviving multiple correction were further analysed within each diagnostic group using stratified LMM’s including a fixed two-way interaction between baseline DNAm and time, adjusting for sex, medication use (only for ADHD groups), and baseline epithelial cell-proportion and batch. Linear models of longitudinal cortical structures were objectively the better fit for the primary cohort’s data than non-linear models (using deviance statistics and the $x^2$ distribution), and subjectively confirmed using diagnostic plots.

To examine whether ADHD status moderated the association between change in DNAm and change in cortical structure, we calculated residual change scores. For each CpG and cortical region, we regressed last-visit values onto first-visit values, and saved the residuals. Each residual represents change that is not explained by the baseline value, with positive values indicating a larger increase (or smaller decrease) than expected. Both brain and DNAm residual change scores were adjusted for chronological age at baseline and interval of time (difference between age at first visit and last visit); DNAm residual change scores were additionally adjusted for baseline batch and epithelial cell-proportions. The moderation effect of ADHD status on the relationship between epigenetic and brain residual change scores was analysed through robust linear regression models, using the *rlm* function from the *MASS* R package, minimising the influence of outliers using a re-weighted least square function [7]. Models were fitted by regressing cortical residual change onto a two-way interaction between ADHD status and DNAm residual change scores, and adjusted for sex and medication use. Residual change scores were scaled across all participants. Separate models were run for each CpG and brain region.

Analyses comparing cases with a history of ADHD and Controls were replicated using data from the Oregon ADHD-1000 cohort (as described above). Moderation by ADHD outcome could not be replicated because 86% of the ADHD participants included in the longitudinal analyses still met diagnostic criteria at the last available timepoint with imaging data, leaving too few participants with remitted ADHD to test moderation.

### SUPPLEMENTARY RESULTS

#### ADHD status differences on change in DNA methylation and change in cortical structures

##### 1) *ADHD history compared to Controls*

For the Primary cohort, analyses identified three CpGs (cg17657037, cg19892195, cg21443143) with significant interactions with residual change scores for surface area (SA), and one CpG (cg17657037) with a significant interaction with residual change scores for cortical thickness (CT). While several patterns emerged, none of these findings survived FDR-correction (**Supplementary Table 2**).

In the Replication cohort, all four analysed CpGs had a significant interaction with regional change scores for SA (cg17657037, cg19892195, cg26901352, cg21443143), and three CpGs with a significant interaction with residual change scores for CT (cg17657037, cg21443143, cg26901352), but none of these findings remained after FDR-correction, which is consistent with the Primary cohort (**Supplementary Table 3**).

##### 2) *ADHD outcome groups (Remitted and Persistent ADHD) and Controls*

Comparisons between ADHD outcome groups (Remitted or Persistent ADHD) to Controls identified three CpGs (cg17657037, cg19892195, cg26901352) with significant interactions with residual change scores for SA, and one CpG (cg26901352) with a significant interaction with residual change scores for CT (**Supplementary Table 6**). Some of these findings overlap those previously identified through comparisons between historical ADHD cases and Controls, and therefore, ADHD outcome may have driven those findings. However, none of these results remained significant after FDR-correction.

##### 3) *ADHD outcome of remitted and persistent ADHD*

The comparison between Remitted and Persistent ADHD groups in the association between DNAm and cortical structure residual change scores was lastly examined, and analyses highlighted one CpG (cg21443143) with a significant negative two-way interaction with residual change scores for SA of the right superior temporal pole (**Supplementary Table 5**). However, this finding had not survived FDR-correction.

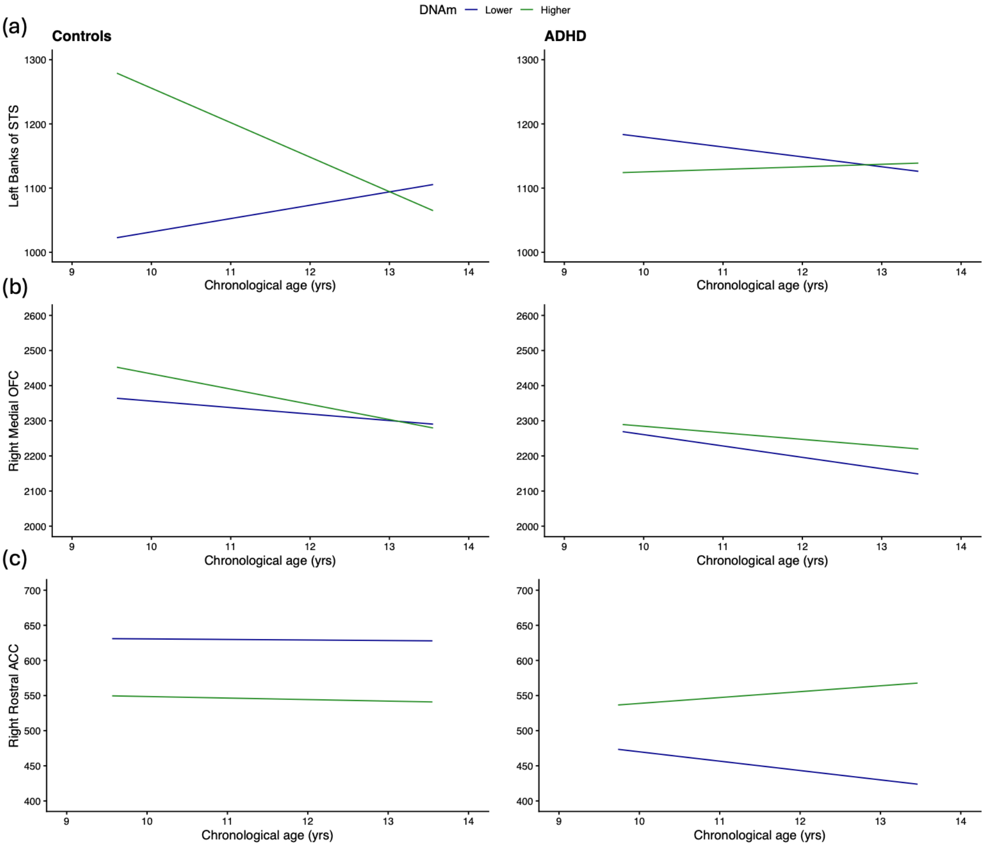


**Supplementary Figure 1.** Surface area development as a function of lower (blue) or higher (green) baseline DNAm, illustrating the varying influence of cg12881363 baseline DNAm on the left banks of the superior temporal sulcus (a), cg17657037 baseline DNAm on the right medial orbitofrontal cortex (b) and cg02968116 baseline DNAm on the right rostral anterior cingulate cortex (c) in Controls and ADHD groups. *Legend: blue line are DNAm values one standard deviation below the mean; green lines are DNAm values one standard deviation above the mean.*

### REFERENCES


1. Nigg JT, Karalunas SL, Mooney MA, Wilmot B, Nikolas MA, Martel MM, et al. The Oregon ADHD-1000: A new longitudinal data resource enriched for clinical cases and multiple levels of analysis. Dev Cogn Neurosci. 2023;60:101222.

2. Mooney MA, Ryabinin P, Wilmot B, Bhatt P, Mill J, Nigg JT. Large epigenome-wide association study of childhood ADHD identifies peripheral DNA methylation associated with disease and polygenic risk burden. Transl Psychiatry. 2020;10(1):8.

3. Reuter M, Schmansky NJ, Rosas HD, Fischl B. Within-subject template estimation for unbiased longitudinal image analysis. Neuroimage. 2012;61(4):1402–18.

4. Hagler DJ, Jr., Hatton S, Cornejo MD, Makowski C, Fair DA, Dick AS, et al. Image processing and analysis methods for the Adolescent Brain Cognitive Development Study. Neuroimage. 2019;202:116091.

5. Benjamini Y, Hochberg Y. Controlling the false discovery rate: a practical and powerful approach to multiple testing. Journal of the Royal statistical society: series B (Methodological). 1995;57(1):289–300.

6. Kuznetsova A, Brockhoff PB, Christensen RH. lmerTest package: tests in linear mixed effects models. Journal of statistical software. 2017;82:1–26.

7. Venables WN, Ripley BD. Modern applied statistics with S. New York: Springer; 2002.
